# Divergent selection causes genetic incompatibilities to accumulate faster than uniform selection

**DOI:** 10.64898/2026.11.30.770221

**Authors:** Shafaat Hossain, Ata Kalirad, Christina Burch, Ricardo B. R. Azevedo

**Affiliations:** Department of Biology and Biochemistry, University of Houston, Texas, USA; Department for Integrative Evolutionary Biology, Max Planck Institute for Biology Tübingen, Tübingen, Germany; Department of Biology, University of North Carolina, Chapel Hill, North Carolina, USA

**Keywords:** Reproductive isolation, Uniform selection, Divergent selection, RNA folding

## Abstract

Reproductive isolation (RI) can accumulate between populations whether they are adapting to the same environment (uniform selection) or to different environments (divergent selection). The rate at which RI builds up under each type of selection remains an open question. Here, we address this question using a biophysical model of RNA folding to simulate populations evolving under allopatry. We demonstrate that divergent selection is a more potent driver of postzygotic RI than uniform selection. We trace this faster accumulation of RI under divergent selection to two underlying causes: divergent selection increases the rate of genetic divergence between populations and causes a more extensive buildup of genetic incompatibilities. Finally, we show that the accumulation of these genetic incompatibilities is inherently environment-dependent and driven by a nonrandom subset of available adaptive mutations: those that are broadly compatible with their native genetic background.

## Introduction

What role does the environment play in speciation? Specifically, are populations more likely to become distinct species when evolving under similar environments (uniform selection) or dissimilar environments (divergent selection)? In principle, speciation can happen under both uniform and divergent selection (Schluter, 2009), which serve as the primary drivers for mutation-order and ecological speciation, respectively. The relative power of uniform versus divergent selection in driving the speciation process remains an unresolved question.

Speciation involves the emergence of reproductive isolation (RI): barriers to gene flow between two populations (Nosil, 2013). RI can take multiple forms, including premating isolation, postmating but prezygotic isolation, and postzygotic isolation, with the relative importance of these barriers differing across cases of speciation (Coyne & Orr, 2004). To investigate which selective regime acts as a more potent driver of speciation, researchers typically use comparative or experimental approaches. Here, we begin by reviewing comparative studies.

Anderson and Weir (2022) analyzed trait differences across vertebrate sister species to infer whether they evolved under uniform or divergent selection. Using model-based inference, they found that the majority of species pairs in their dataset were more likely to have evolved under uniform, rather than divergent, selective pressures acting on ecologically relevant traits. This finding suggests two non-mutually exclusive possibilities: either uniform selection is more prevalent in nature and thus accounts for a greater number of speciation events, or it is inherently more effective at generating RI. Neither of these possibilities can be ruled out a priori. Note, however, that uniform selection has historically received less attention in the literature than divergent selection (Nosil, 2012; Schluter, 2009). In another comparative study, Funk et al. (2006) conducted a broad comparative analysis of over 500 species pairs across diverse plant, invertebrate, and vertebrate taxa. By quantifying ecological divergence in habitat, diet, and body size, they statistically isolated the association between ecological divergence—a quantitative proxy for divergent selection—and specific components of RI. Notably, their findings demonstrated a significant positive correlation between ecological divergence and prezygotic isolation, but not between ecological divergence and postzygotic isolation.

While a controlled comparison between uniform and divergent selection is not feasible in natural populations, it can be executed experimentally. A recent meta-analysis by Jarrett et al. (2025) analyzed 34 experimental speciation studies across arthropods, yeast, and vertebrates using Bayesian models to compare standardized reproductive isolation effect sizes. Although the authors concluded that divergent selection produces significantly greater RI than uniform selection, the available data are heavily biased toward premating barriers, which constitute 91.7% of the total dataset. Specifically, of the 1,723 effect sizes extracted, only 142 address postmating isolation, and a mere 34 specifically measure hybrid fitness. Furthermore, experimental studies incorporating both uniform and divergent selection regimes within the same study remain rare: only three such instances exist to date to our knowledge (Bendixsen et al., 2025; Dettman et al., 2007, 2008). These studies are discussed next.

Dettman et al. (2007) compared the power of uniform and divergent selection in generating postzygotic RI in budding yeast *Saccharomyces cerevisiae*. They evolved 12 replicate populations, all derived from a single progenitor, for 500 generations in one of two stressful environments: high salinity (S) or low glucose (G). To assess RI, they constructed hybrids between populations adapted to different environments (S/G hybrids), between replicate populations adapted to the same environment (S/S or G/G hybrids), and within replicate populations (controls). Within population controls exhibited the highest meiotic efficiency (the lowest RI), uniform selection hybrids (S/S or G/G) showed intermediate efficiency, and divergent selection hybrids (S/G) exhibited the lowest efficiency. This ranking (control > uniform > divergent) indicates that divergent selection generated stronger RI than uniform selection over the same period of time. Consistent with this result, a different study in budding yeast (Bendixsen et al., 2025) and a study in another fungus, *Neurospora* (Dettman et al., 2008), also found that divergent selection generally produced more postzygotic RI than uniform selection.

Anderson et al. (2010) investigated the genetic basis of the low fitness of hybrids between two particular divergent populations and found that it was caused by a genetic incompatibility between a mutation in the *PMA1* gene that appeared in the S line and a mutation in the *MKT1* gene that appeared in the G line. Each mutation was beneficial in the population where it evolved. However, when these two mutations were combined in the same individual, they caused it to have low fitness in the low glucose environment. This is an example of a Dobzhansky-Muller incompatibility or DMI (Dobzhansky, 1937; Muller, 1942). DMIs are a common cause of postzygotic RI (Frayer et al., 2025).

DMIs have also been observed to evolve under uniform selection in laboratory experiments (Kvitek & Sherlock, 2011; Ono et al., 2017). For instance, Ono et al. (2017) evolved populations of budding yeast in the presence of the fungicide nystatin. They made pairwise combinations of early adaptive mutations and identified DMIs in over half the cases: the double mutant was less fit than at least one of the single mutants, a genetic interaction known as sign epistasis. These studies demonstrate that ecological divergence is not a strict requirement for the formation of postzygotic barriers.

While divergent selection is typically viewed as the primary driver of speciation (Nosil, 2012; Schluter, 2009), both a theoretical model and an a priori argument challenge this view. Theoretically, Chevin et al. (2014) used a generalized version of Fisher’s geometric model (Fisher, 1930) to show that postzygotic RI depends on the populations’ initial state of maladaptation and the dimensionality of the niche rather than on the type of selection. Along similar lines, Ono et al. (2017) made an a priori argument that uniform selection may actually be a more potent driver of DMI evolution. They argued that since uniform selection is more likely to select for adaptive mutations in functionally related genes than divergent selection and that mutations in genes involved in the same biological processes are more likely to interact negatively (Costanzo et al., 2016), resulting in DMIs.

Computational approaches provide a powerful means of addressing evolutionary questions that are precluded by feasibility constraints of empirical systems. Here, we employ a population-genetic framework based on RNA secondary structure folding (Lorenz et al., 2011) to simulate population divergence across different environments. The RNA model has been used for investigating mutational robustness (Ancel & Fontana, 2000; Van Nimwegen et al., 1999), evolvability (Draghi et al., 2010; Wagner, 2007), molecular evolution (Draghi et al., 2011), and the accumulation of genetic incompatibilities (Kalirad & Azevedo, 2017; Kalirad et al., 2024).

This framework circumvents two constraints inherent in current empirical and experimental studies. First, identifying the precise count of genetic incompatibilities is notoriously difficult in natural and experimental systems; in contrast, the RNA model allows for the exact quantification of these incompatibilities, measured directly through the frequency of deleterious single-nucleotide introgressions. Second, exhaustively tracking the dynamic supply of beneficial mutations across varying levels of adaptation, or determining how an adaptive variant’s fitness effect shifts when introgressed into alternative genetic backgrounds is not yet feasible in experimental systems. The RNA model resolves these limitations by providing a system to map the context-dependency of beneficial mutations across diverse genetic backgrounds and environments.

Here, we evolved pairs of populations in allopatry under either uniform or divergent selection regimes until reaching a predefined genetic distance, periodically tracking RI and the accumulation of genetic incompatibilities between evolving lineages. We show that divergent selection is a more potent driver of postzygotic isolation than uniform selection. Mechanistically, adaptive mutations in one population incur a higher fitness cost when introgressed into a background evolving under divergent selection, accelerating the emergence of a greater number of genetic incompatibilities.

## Materials and Methods

### Genotype and phenotype

The genotype is an RNA sequence of length *L*. In all simulations summarized in this paper we used *L* = 100 nucleotides. Genotypes are haploid, and the phenotype associated with a particular genotype is its minimum free-energy secondary structure, as determined using the ViennaRNA package version 2.6.4 with default parameters (Lorenz et al., 2011).

### Fitness function

We used a modified version of the fitness function introduced by Kalirad et al. (2024). The fitness of a sequence *i* was defined as:

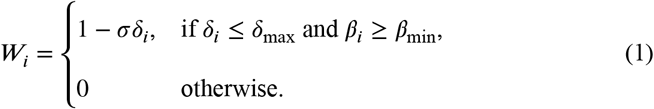

where *δ_i_* is the base-pair distance between the structure of sequence *i* and a defined optimal structure; *σ* dictates the strength of selection against structural deviation from the optimum; *δ*_max_ represents the maximum permissible base-pair distance from the optimum structure; *β_i_* represents the number of base pairs in the secondary structure of sequence *i*; and *β*_min_ represents the minimum number of base pairs required for a sequence to remain viable. The optimum is randomly generated and selected if it has at least *β*_min_ base pairs.

Base-pair distance represents the number of base pairs that must be broken or formed to transform one secondary structure into another, which is a quantitative measure of structural distance between two given secondary structures. Under this model, populations undergo selection to reduce their distance to the optimum structure. For all simulations, we utilized *σ* = 0.025, *δ*_max_ = 12, and *β*_min_ = 15 (Figure 1).

**Figure 1:**
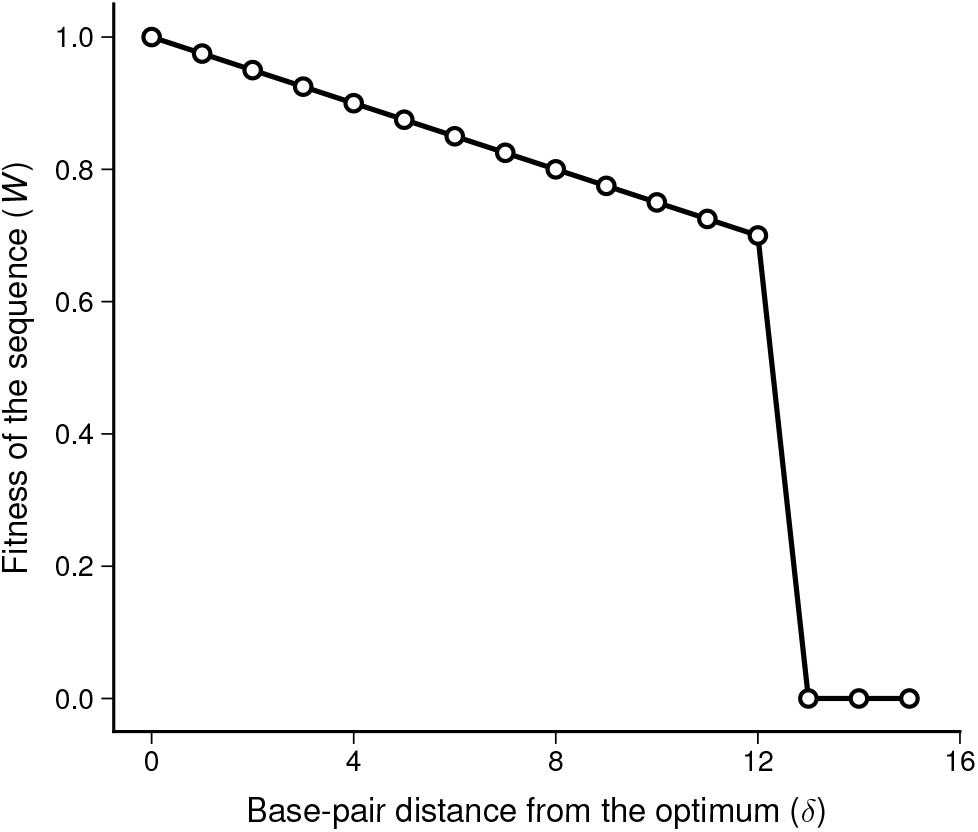
Fitness as a function of RNA secondary structure base-pair distance. As described in Equation 1, fitness declines linearly as the base-pair distance (*δ*) from the optimal reference structure increases until a threshold of *δ* = *δ*_max_ is reached; any sequence with a base-pair distance exceeding this threshold (*δ* > *δ*_max_ = 12) is considered non-viable.

### Genetic diversity

Nucleotide diversity at a single polymorphic locus was calculated as:

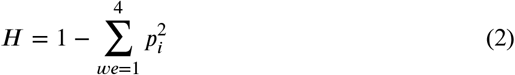

where *p_i_* represents the frequency of nucleotide *i*.

### Experimental design

A schematic representation of the experimental design is provided in Figure 2. The simulation begins with a single population of *N* = 100 genotypes, which evolves until it reaches an approximate equilibrium nucleotide diversity (Equation 2). Population size of *N* = 100 was maintained in each generation across all simulations.

**Figure 2:**
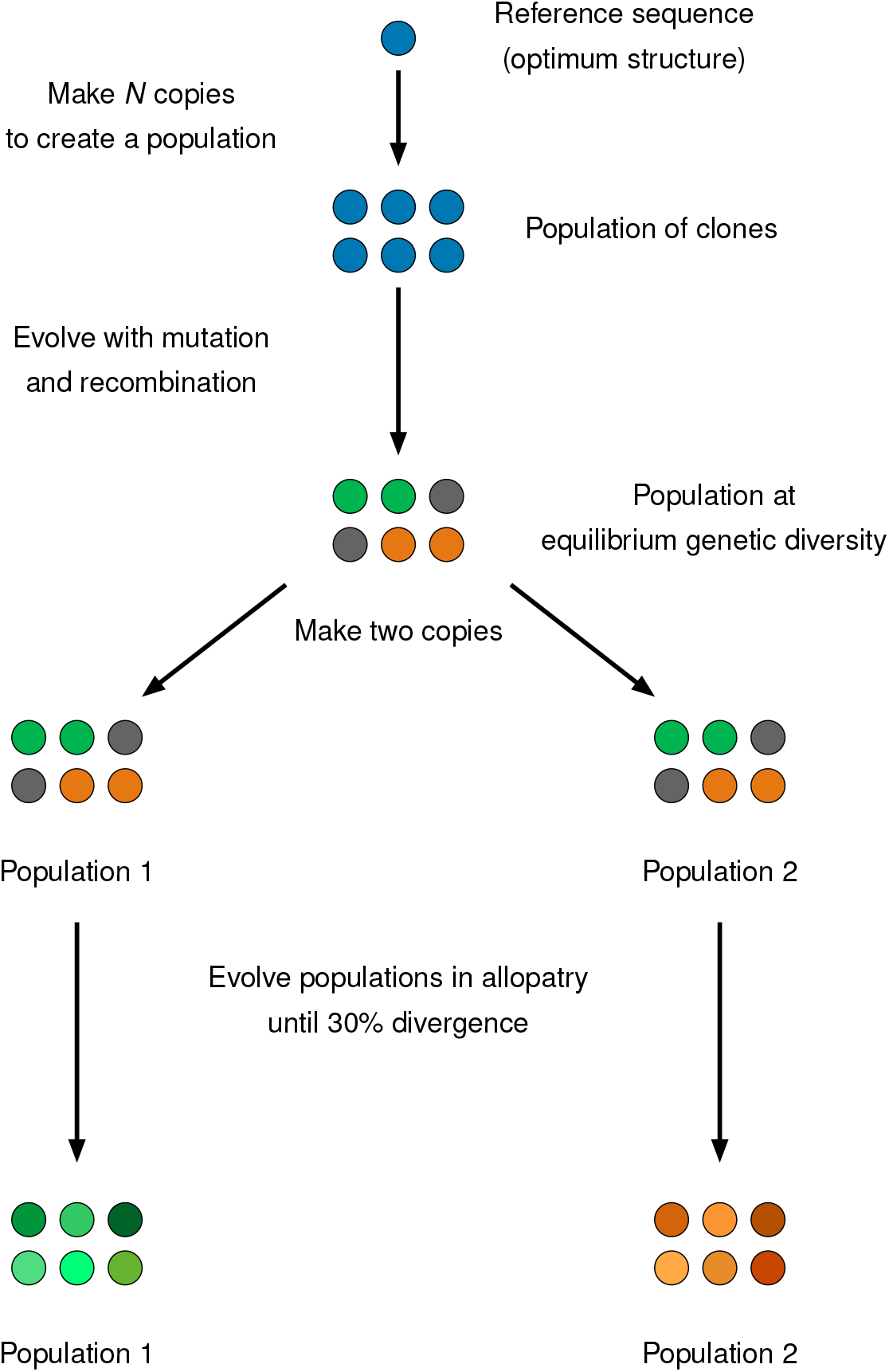
Experimental design for the evolutionary simulations. The process begins with a single reference sequence, which is replicated to create population of identical haploid individuals. The ancestral population is then evolved under a Wright-Fisher model with a fixed mutation rate and free recombination until it reaches equilibrium nucleotide diversity. The population at equilibrium is then duplicated to get two independent lineages, Population 1 and Population 2. The independent lineages are then evolved in allopatry until they achieve a genetic differentiation threshold of 30% as measured by Jost’s *D*.

Once the ancestral population reaches an approximate equilibrium nucleotide diversity, it is duplicated to get two lineages. These lineages then evolve in parallel with a migration-selection-recombination-mutation life cycle under a Wright-Fisher model. The lineages continue to evolve until they achieve a genetic differentiation threshold of 30%, quantified using Jost’s *D* (Jost, 2008). To investigate how environmental factors influence the accumulation of postzygotic RI, we implemented three distinct selective regimes:

A. **Divergent selection:** The two populations are transferred to two distinct environments. Each environment is defined by an optimal RNA structure; fitness of a given genotype in an environment is defined by its structural proximity (measured in base-pair distance) to the reference structure in that environment. The distance between two given environments is quantified as the base-pair distance between their respective optimal reference structures. Each population moves to an environment *d* base-pairs away from the ancestral optimum, and 2*d* away from the optimum of the other lineage. This regime tests how adaptive divergence contributes to the formation of postzygotic barriers.
B. **Uniform selection:** Both populations are transferred to the same novel environment, situated at a distance of *d* base pairs away from the ancestral optimum. This treatment isolates the effects of environmental change *per se* from the effects of environmental divergence.
C. **Control:** Both populations are maintained in the ancestral environment without any environmental shift, continuing to evolve under the original selective optimum.

This framework allows us to compare the relative effects of uniform selection, divergent selection, and genetic drift on RI when genetic distance between the populations in each treatment is controlled. By varying the distance from the ancestral phenotypic optimum (*d*) from 1 to 4, we evaluate how different degrees of environmental divergence affect the accumulation of RI.

#### Other evolutionary processes

Mutations were modeled as a binomial process, where each site mutates with a probability equal to the per-site mutation rate *μ* per generation. If mutation happened at a site, the nucleotide at that site mutated into one of three alternative nucleotides with equal probability. Insertion and deletion mutations were not considered. For the simulations discussed herein, we employed a genome-wide mutation rate of *U* = *μL* = 0.1.

Individuals had a haplontic life cycle: random mating resulted in the fusion of pairs of individuals to form transient diploids that immediately underwent meiosis. Each mating event produced only one offspring. Individuals are picked for reproduction with probabilities proportional to their fitness and randomly paired for mating. Crossovers occurred independently with a probability of 0.5.

### Sampling and assays

Population pairs were evolved until they reached a genetic distance of *D* = 0.3. The interval between *D* = 0 and *D* = 0.3 was divided into 20 regularly spaced divergence thresholds (*D* = 0, 0.015, 0.03…0.3). *D* between populations was measured in every generation. At any given generation, if *D* reached a predefined threshold for the first time, assays were performed. This sampling method ensures that the results can be compared at equivalent levels of genetic distances between different treatments, regardless of the number of generations required to reach them. Assays at all sampling intervals were restricted to viable individuals only (*W* > 0). For assays requiring reciprocal pairing between populations, viable individuals from two populations were randomly paired, and any unpaired individual remaining was discarded.

### Rate of genetic divergence

For a given pair of populations, if at generation *t*1 and *t*2 (where *t*2 > *t*1), the genetic distances between the populations are *D*1 and *D*2 respectively, then between generation *t*1 and *t*2 the rate of divergence for the populations was calculated as:

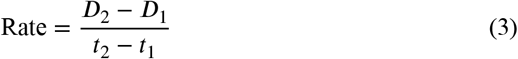

The degree of postzygotic reproductive isolation (RI) between two populations evaluated in environment *ε* is defined as:

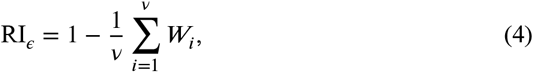

where *ν* represents the number of total hybrids, and *W_i_* represents the fitness of the *i*-th recombinant genotype relative to the native parent when measured in environment *ε* (Kalirad et al., 2024). Under divergent selection, the two parental genotypes originate from distinct environments and are each viable in their native environment, though not necessarily in the alternative one. Postzygotic RI is measured across both environments, and the mean RI is reported.

### Genetic incompatibilities

To investigate the genetic incompatibilities underlying RI, strong and weak incompatibilities were identified through introgression assays, as depicted in Figure 3. Single-nucleotide introgressions were performed from a donor sequence to a recipient sequence, and the fitness outcome of each introgression was evaluated according to Equation 1. Depending on the fitness consequence of an introgression in the recipient sequence, incompatibilities were divided into two categories:

A. **Strong incompatibilities:** If the recipient sequence was non-viable after introgression (*W*_int_ = 0), it was considered a strong incompatibility.
B. **Weak incompatibilities:** If the recipient sequence was viable after introgression, but its fitness was lower than that of the original recipient sequence (0 < *W*_int_ < *W*_rec_), it was considered a weak incompatibility.

**Figure 3:**
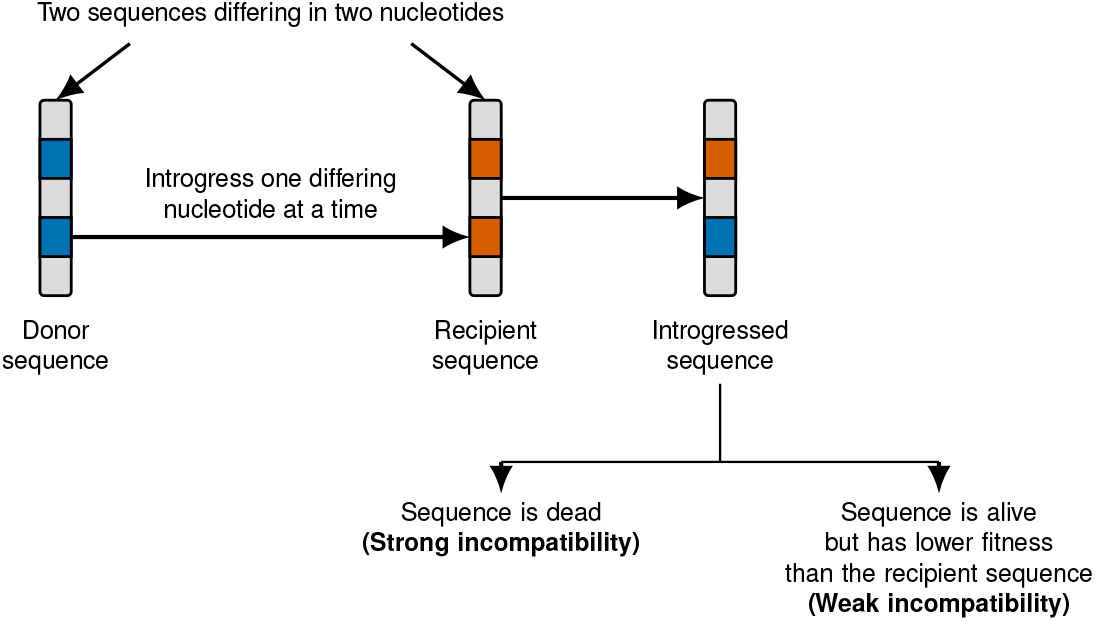
Introgression assay used to detect and quantify genetic incompatibilities. To identify incompatibilities between diverging populations, single nucleotides from a donor sequence were introgressed into a recipient sequence at positions where the two sequences differ and the fitness of the single mutant was evaluated. This process was repeated for each nucleotide difference. Incompatibilities were classified into two categories based on the fitness of the introgressed sequence. Strong incompatibilities were defined as rendering the introgressed sequence non-viable. Weak incompatibilities were defined as causing the introgressed sequence to be viable but with a lower fitness relative to the original recipient sequence.

### Genetic robustness

We defined the genetic robustness (*ρ_i_*) of genotype *i* as the mean fitness of all its single mutant neighbors relative to the unmutated genotype:

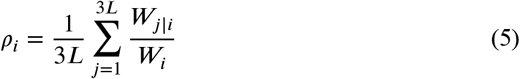

where *W_i_* represents the fitness of genotype *i* and *W_j_*_|*i*_ is the fitness of its *j*-th mutational neighbor.

### Characterization of adaptive landscapes

#### Quantifying adaptive mutations and their relative fitness effect

To quantify accessible adaptive variants, we evaluated the one-step mutational neighborhood of a given focal sequence, which comprises all possible single-nucleotide point mutations. To scale this metric to the population level across *ν* viable individuals, we calculated the mean adaptive mutation count (***M̄***) as:

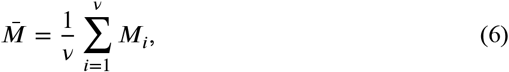

where *M_i_* represents the total number of beneficial mutations in the single-mutation neighborhood of viable individual *i*. Similarly, we defined the population-wide mean adaptive effect size across all viable individuals with at least one beneficial mutation as:

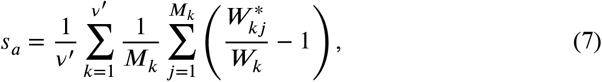

where *M_k_* represents the number of accessible beneficial mutations for individual *k*, *ν*^′^ denotes the total number of individuals satisfying *M_k_* > 0, and *W^*^_kj_*/*W_k_* represents the relative fitness of the *j*-th beneficial variant.

#### Quantifying selection coefficients of adaptive mutations

To evaluate the fitness effects of mutations within and between populations, we computationally generated the complete set of single-step 300 mutational neighbors for every assayed sequence. The selection coefficient (*s*) of each mutational neighbor was calculated as:

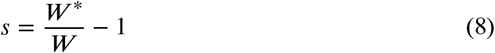

where *W* ^∗^ represents the fitness of the mutant genotype and *W* represents the fitness of the wild-type genotype. We categorized a mutation as adaptive (beneficial) if it yielded a positive selection coefficient (*s* > 0). To quantify the fitness effect of an adaptive mutation in either its native focal population (*s*) or a non-focal (*s̃*) population, we quantified its median selection coefficient in the subset of genotypes that did not already carry that specific mutation.

### Statistical Analysis

Main effects and interaction terms were evaluated using Analysis of Variance (ANOVA) with Type II sums of squares implemented in the car package (v3.1-2; Fox and Weisberg, 2019). Using these fitted models, we calculated estimated marginal means (EMMs) on the log scale via the emmeans package (v2.0.3; Lenth and Piaskowski, 2026). For each response variable, we reported the back-transformed EMM ratio comparing the divergent treatment to the uniform treatment (Divergent / Uniform) along with its 95% confidence interval. Statistical significance for these contrasts was determined by extracting *P*-values testing the null hypothesis that there is no proportional difference between treatments (*H*_0_ ∶ EMM ratio = 1).

## Results

All results were derived from 200 independent replicate simulations. All analyses presented in the main text evaluate populations adapting to an environment displaced *d* = 2 base pairs from the ancestral optimum, corresponding to an inter-lineage environmental distance of 2*d* = 4 under divergent selection.

### Divergent selection maintains a higher rate of evolutionary divergence

As populations diverge, postzygotic RI among populations tends to increase (Bolnick & Near, 2005; Coughlan & Matute, 2020; Coyne & Orr, 1989; Edmands, 2002; Giraud & Gourbière, 2012; Jewell et al., 2012; Larcombe et al., 2015; Lijtmaer et al., 2003; Liti et al., 2006; Moyle et al., 2004; Presgraves, 2002; Rabosky & Matute, 2013; Sasa et al., 1998; Scopece et al., 2007; Stelkens et al., 2010). Thus, a selection regime could potentially promote speciation in one of two non-mutually exclusive ways: by increasing the rate of divergence or by increasing the rate of increase in RI. We started by testing the first possibility. We found that under both uniform and divergent selection, divergence between populations is initially fast, but above a genetic divergence of *D* ≈ 0.1, the rate of divergence slows down (Figure S1). Both selective regimes showed similar patterns, with divergent selection exhibiting a ≈ 6% higher divergence rate than uniform selection (Table S1).

### Divergent selection promotes faster accumulation of RI and genetic incompatibilities

Because divergent selection exhibits a higher rate of divergence than uniform selection, it may accelerate speciation primarily by driving faster genomic divergence. To investigate this possibility, we first evaluated the accumulation of RI as a function of chronological time (measured in generations), an approach that does not account for variations in genetic distance. Under this generational framework, divergent selection accumulated RI significantly faster, exhibiting a ≈ 34% higher overall level of isolation compared to uniform selection (Figure 4A, Table S2). To determine whether divergent selection enhances RI independent of genetic distance, we next compared both treatments across standardized genetic distance levels. Notably, even when controlling for genetic distance, divergent selection maintained a ≈ 25% higher level of isolation relative to uniform selection (Figure 4B, Table S3).

**Figure 4:**
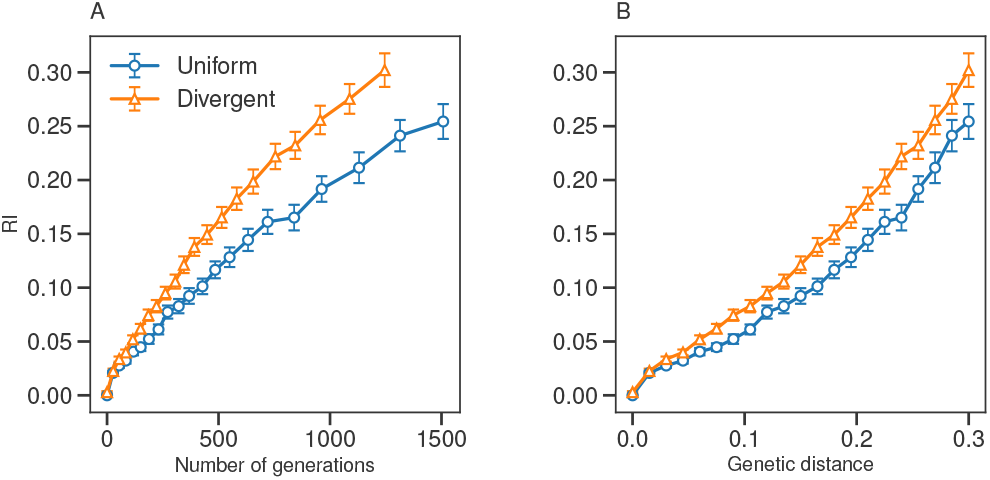
RI accumulates faster under divergent selection. (A) When RI is measured as a function of the number of generations, divergent selection (orange triangles) shows faster RI accumulation over generations compared to uniform selection (blue circles), driven by a faster rate of divergence. (B) Even when genetic distance (*D*) is controlled, divergent selection still accumulates RI faster. Simulations were conducted with an environmental displacement of *d* = 2 from the parental optimum, corresponding to an inter-lineage distance of 2*d* = 4. Error bars represent 95% confidence intervals.

To assess how reproductive isolation scales with environmental distance, we quantified RI across *d* values ranging from 1 to 4 (Figure S4). Across all tested distances, divergent selection consistently generated significantly higher levels of RI than uniform selection, with the difference between selection regimes widening as environmental distance increased (Figure S4).

To determine whether local adaptation accompanies the accumulation of RI, we quantified the fitness of each lineage in both its native and alternative environments across the evolutionary trajectory. Divergent selection resulted in pronounced local adaptation; the fitness of each lineage progressively increased within its native environment but steadily declined in the alternative environment (Figure 5B–C). Concurrently, as genetic divergence advanced, the fitness of hybrids generated by crossing the two lineages decreased across all selective regimes, with a steeper decline observed under divergent selection than under uniform selection (Figure 5A–C).

**Figure 5:**
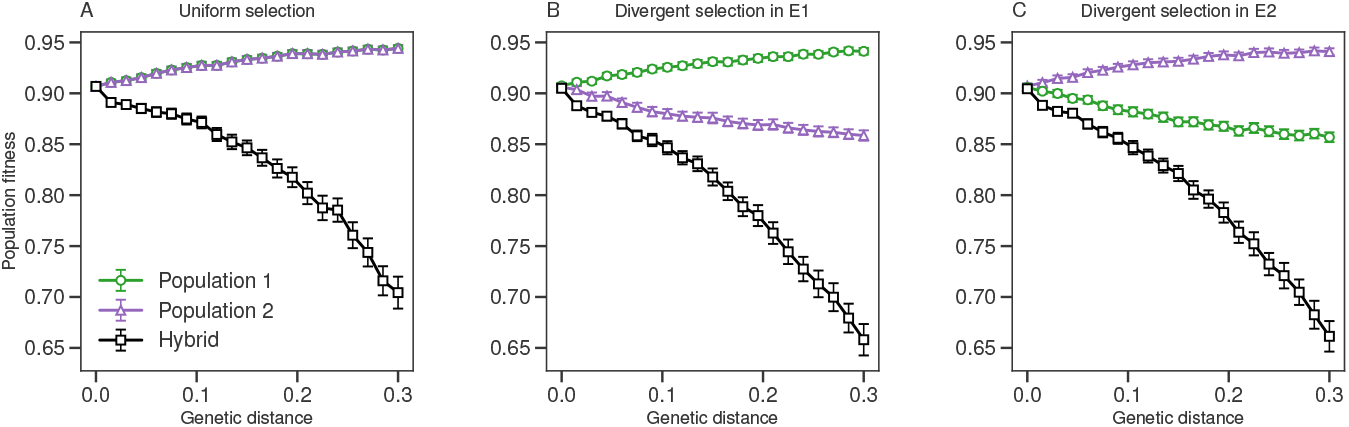
Local adaptation of populations. Mean population fitness across a genetic distance gradient is shown for Population 1 (green circles), Population 2 (purple triangles), and their hybrid offspring (black squares) under (A) uniform selection, (B) divergent selection in environment 1, and (C) divergent selection in environment 2. Divergent selection shows local adaptation: as divergence proceeds, the fitness of the parental lineages increases in their native environments but decline in the alternative environments (B, C). Hybrid fitness decreases across all regimes as genetic divergence proceeds; however, the decline is more severe under divergent selection. Simulations were conducted with an environmental displacement of *d* = 2 from the parental optimum, corresponding to an inter-lineage distance of 2*d* = 4. Error bars represent 95% confidence intervals.

In this model, RI is accumulated exclusively through the buildup of negative epistatic interactions between evolving populations. To uncover the specific epistatic interactions driving RI, we systematically evaluated the fitness consequences of individual divergent loci using single-locus introgression assays. By individually substituting each polymorphic nucleotide from a donor genotype into a recipient background, we isolated its independent contribution to RI. These single-nucleotide introgressions were classified by their fitness cost: an event was defined as a strong incompatibility if it was completely lethal to the recipient background, and as a weak incompatibility if it caused a non-lethal fitness reduction.

Consistent with the dynamics observed for RI, the accumulation of both strong and weak genetic incompatibilities was significantly higher under divergent selection. Specifically, divergent selection exhibited a ≈ 4% higher accumulation of strong incompatibilities (Table S6) and a ≈ 25% higher accumulation of weak incompatibilities (Table S7) relative to uniform selection.

To investigate how changing population size affects the relative accumulation of RI between treatments, we evolved population sizes of 50 and 500 under either uniform or divergent selection. Interestingly, for population sizes *N* = 50 and *N* = 500, divergent selection on average exhibited ≈ 10% higher (Table S4) and ≈ 46% higher (Table S5) RI compared to uniform selection, respectively (Figure S2). Note that for *N* = 100, divergent selection exhibited ≈ 25% higher RI (Figure 4B, Table S3), which is an intermediate effect between *N* = 50 and *N* = 500. Overall, these results indicate that increasing population size makes divergent selection a more potent driver of RI.

**Figure 6:**
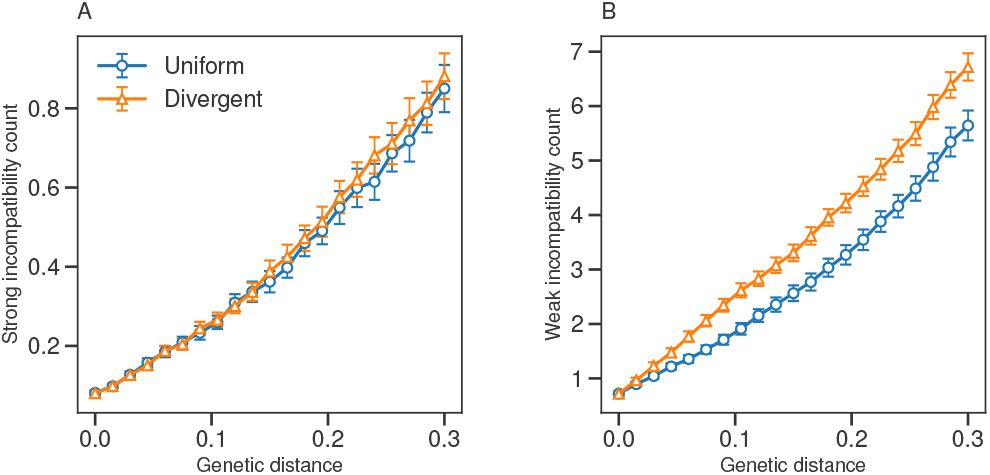
Accumulation of strong and weak genetic incompatibilities for both treatments. The accumulation of (A) strong (lethal) and (B) weak (non-lethal but deleterious) incompatibilities with divergence for the divergent (orange triangles) and uniform (blue circles) selection treatments. Divergent selection results in higher counts of both types of incompatibilities, but the difference is more pronounced for weak incompatibilities. Simulations were conducted with an environmental displacement of *d* = 2 from the parental optimum, corresponding to an inter-lineage distance of 2*d* = 4. Error bars represent 95% confidence intervals.

### Genetic robustness does not explain the differential accumulation of incompatibilities

Given the distinct trajectories of genetic incompatibility accumulation between the two selective regimes, we next sought to identify the underlying mechanism driving this divergence. A compelling candidate is mutational robustness, which has previously been shown to modulate the rate of reproductive isolation by accelerating the buildup of incompatibilities between allopatric populations (Kalirad et al., 2024) evolving under uniform selection. To test whether distinct shifts in robustness could explain the differences observed under uniform versus divergent selection, we tracked average mutational robustness (ρ̄). However, the accumulation of mutational robustness did not differ significantly between selection regimes (Figure S3, Table S8). Consequently, differences in mutational robustness cannot account for the differential accumulation of genetic incompatibilities between these two selective regimes.

### Adaptive dynamics can explain the differential accumulation of incompatibilities

Having excluded mutational robustness as the driving mechanism, we hypothesized that the accelerated accumulation of incompatibilities under divergent selection instead stems from distinct adaptive dynamics: a higher cross-population fitness cost of adaptive mutations. To test this hypothesis, we first quantified the supply of adaptive mutations throughout the evolutionary trajectory, before evaluating their corresponding selection coefficients across populations.

#### The pool of available adaptive mutations decays as adaptation proceeds

To quantify the supply of these mutations, we focused on the period following the environmental shift that initiates our experimental treatments (see Materials and Methods). Because this shift leaves the populations initially maladapted to their new conditions (Figure 5), we hypothesized that this maladaptation would yield an elevated supply of accessible beneficial mutations (***M̄***), or a greater mean adaptive effect size (*s_a_*), or both. To test this hypothesis, we quantified the baseline supply of adaptive mutations across the evolutionary trajectory (Equation 6). As predicted, immediately following the environmental shift (*D* = 0), the treatment populations possessed a higher count of available adaptive mutations relative to the control baseline (Figure 7A). As the populations adapted and gained fitness, however, this mutational supply steadily declined, eventually converging with the control baseline. In contrast to these supply dynamics, the mean adaptive effect sizes (Equation 7) in both control and treatment populations followed a stable, highly similar trajectory throughout divergence (Figure 7B) with a selection coefficient of *s_a_* ≈ 4%.

**Figure 7:**
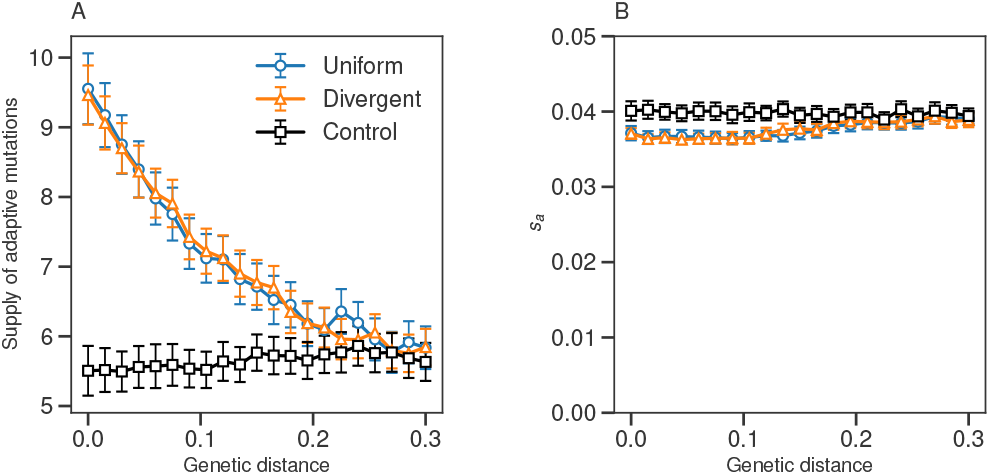
Supply and fitness effects of adaptive mutations. Adaptive mutation dynamics are shown for the uniform selection (blue circles) and divergent selection (orange triangles) treatments, contrasted against a control baseline evolved in the ancestral environment (black squares). (A) Total number of available adaptive mutations per individual per generation; uniform and divergent treatment populations initially exhibit an elevated count due to environmental maladaptation, which subsequently declines to control levels as adaptation proceeds. (B) The average selection coefficients of adaptive mutations counted in A. Simulations were conducted with an environmental displacement of *d* = 2 from the parental optimum, corresponding to an inter-lineage distance of 2*d* = 4. Error bars represent 95% confidence intervals.

### Rank-dependent cross-population selection coefficients of adaptive mutations

Because these global trajectories evaluate fitness effects of mutations within their native (focal) backgrounds and environments, they cannot capture the cross-population effects that underpin accumulation of genetic incompatibilities. We reasoned that the key distinction between selective regimes that drive the differential accumulation of genetic incompatibilities lies not in the average focal effect, but in how specific subsets of adaptive mutations—namely, those that are broadly compatible within the focal population—perform when introduced into the alternative (non-focal) population. Consequently, we hypothesized that this nonrandom subset simultaneously drives within-population environmental adaptation and between-population incompatibility accumulation.

To test this hypothesis, we first identified the complete set of adaptive mutations within a population (see Materials and Methods). For each adaptive mutation identified, we measured its selection coefficients in both the focal and the non-focal genotypes that did not carry that mutation. We then ranked the adaptive mutations based on their median selection coefficient in the focal genotypes. The selection coefficients of top 80% and 90% of the ranked beneficial mutations in both the focal (*s*) and the non-focal (*s̃*) genotypes are presented in Figure 8.

**Figure 8:**
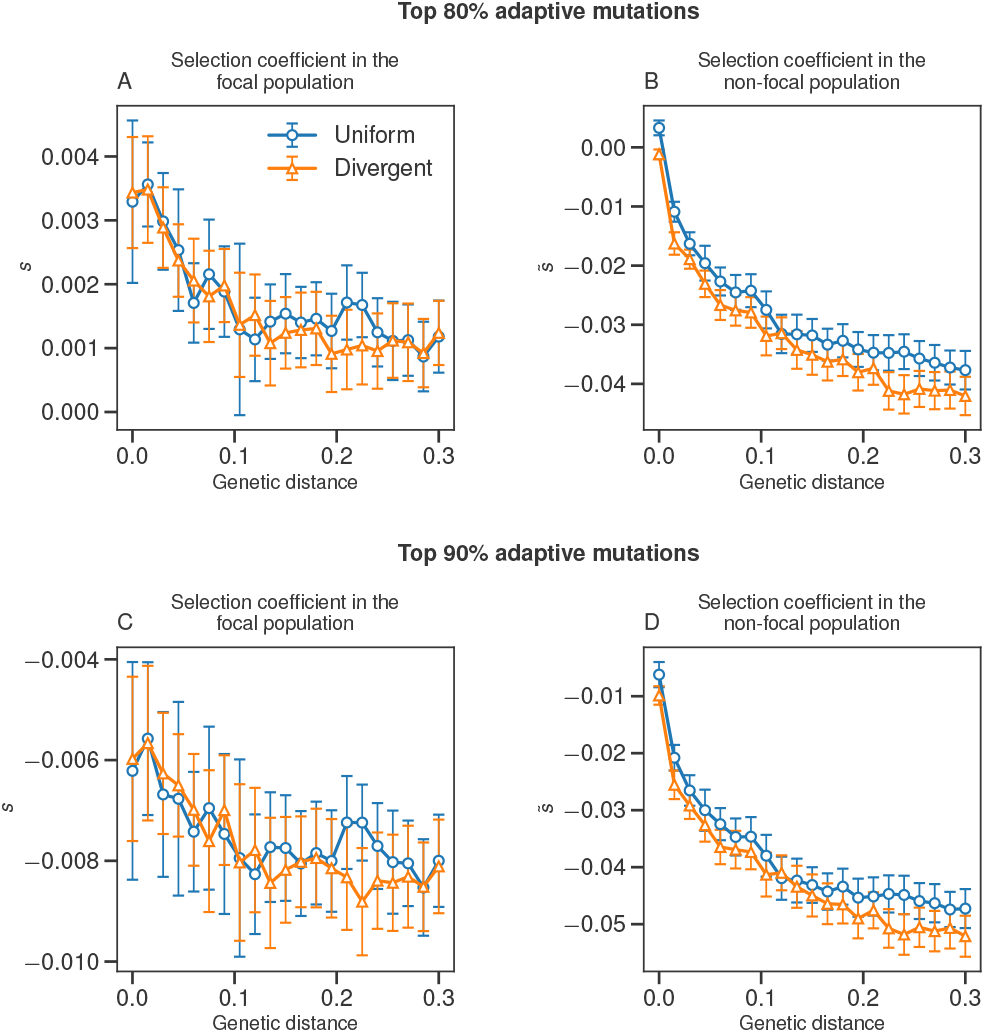
Both focal and cross-population selection coefficients decline with genetic distance. (A, **C)** The median selection coefficients (*s*) of available adaptive mutations measured in their native (focal) genetic backgrounds. (A) and (C) show selection coefficients of top 80% and 90% beneficial mutations, respectively. **(B, D)** The corresponding cross-population selection coefficients (*s̃*) for these exact mutations when introgressed into the non-focal populations. Both the top 80% (B) and top 90% (D) mutational tiers show that *s̃* becomes increasingly negative as populations diverge, but divergent selection (orange triangles) induces more cross-population fitness cost compared to uniform selection (blue circles). Simulations were conducted with an environmental displacement of *d* = 2 from the parental optimum, corresponding to an inter-lineage distance of 2*d* = 4. Error bars represent 95% confidence intervals.

For both the top 80% and 90% of adaptive mutations, the cross-population selection coefficients (*s̃*) closely mirrored the broader trajectory of incompatibility accumulation (Figure 8B, 8D). Specifically, *s̃* was consistently more negative under divergent selection compared to uniform selection beginning at the earliest stages of divergence. This aligns with the accelerated accumulation of weak incompatibilities observed in the divergent regime (Figure 6). However, while the median *s* for the top 80% of mutations remained strictly positive (*s* > 0), expanding the inclusion criteria to the top 90% shifted the median effect below zero (*s* < 0) (Figure 8A, 8C). Because mutations yielding deleterious effects across the majority of native genetic backgrounds are highly unlikely to rise in frequency, these data suggest that realized adaptation in these populations is predominantly driven by the top 80% of available adaptive mutations, or perhaps an even more restricted subset.

### Higher accumulation of RI under divergent selection requires high mutation supply

If mutation supply is reduced from *NU* = 10 to *NU* = 1, the relative accumulation of RI becomes lower under divergent selection. Under *NU* = 1, the divergent selection treatment evolved only ≈ 6% higher RI than uniform selection (Figure 9, Table S9), compared to 25% higher RI observed under *NU* = 10 (Figure 4B, Table S3).

**Figure 9:**
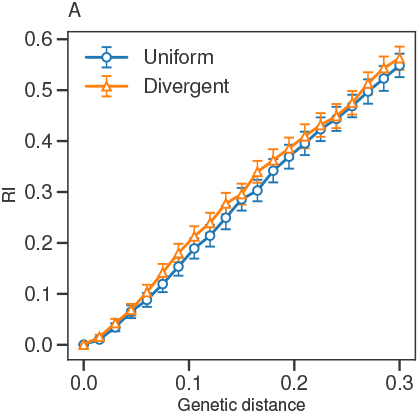
Accumulation of RI in different treatments under low mutation supply. If mutation supply is lowered from *NU* = 10 to *NU* = 1, the relative advantage of RI accumulation under divergent selection is reduced.

## Discussion

Since comparative analyses of natural species pairs cannot directly measure historical divergence rates, researchers typically use genetic distance as a proxy to compare RI across populations (Coyne & Orr, 1989; Funk et al., 2006). In our model, divergent selection increases RI not only by accelerating the rate of divergence relative to uniform selection, but also by generating greater RI when divergence is controlled. Note that although two prior experimental evolution studies (Bendixsen et al., 2025; Dettman et al., 2007) evolved populations under uniform selection and divergent selection for an equal number of generations and found that divergent selection generally produced stronger postzygotic RI, it remains unclear whether this pattern holds when genetic distance is controlled. Testing this distinction represents an important avenue for future empirical work.

Previous experimental evolution studies directly comparing uniform and divergent selection (Bendixsen et al., 2025; Dettman et al., 2007, 2008) focused primarily on overall hybrid fitness, as practical constraints often preclude detecting fine-scale genetic incompatibilities. A key strength of our approach is the capacity to explicitly identify individual incompatibilities and partition postzygotic barriers into lethal versus non-lethal components. Intriguingly, our results show that the difference in RI accumulation between uniform and divergent selection is driven primarily by non-lethal (weak) rather than lethal (strong) incompatibilities (Figure 6).

Our finding that divergent selection generates greater postzygotic RI than uniform selection aligns with previous work in the Avida artificial life platform, where traits are complex and involve multiple loci and epistasis, similarly demonstrated that divergent selection produces greater postzygotic RI (Anderson & Harmon, 2014). However, the characterization of DMIs in Anderson and Harmon (2014) was explicitly environment-independent. In contrast, the genetic incompatibilities quantified in our study are inherently environment-dependent. This approach aligns closely with empirical biological systems: Anderson et al. (2010) demonstrated that genetic incompatibilities in yeast can be sensitive to the environmental context. Our results differ, however, from those of Chevin et al. (2014), who used a generalized version of Fisher’s geometric model (FGM) to show that RI does not differ between uniform and divergent selection. This specific discrepancy likely stems from fundamental differences between the frameworks; for instance, our biophysical model operates on a discrete sequence space of linear nucleotide sequences and discrete secondary structure phenotypes, whereas Chevin et al. (2014) employ FGM, which represents genotypes as collections of vectors in a continuous, multidimensional phenotype space.

A key limitation of our framework is the absence of phenotypic plasticity. Although our model incorporates differing environmental optima, it does not account for the physical environment of the RNA, such as the presence of ions. Therefore, RNA structures do not conditionally adjust to any physical environment in this model. The inability to conditionally adjust may accelerate postzygotic RI by amplifying trade-offs between diverging lineages. Incorporating dynamic physical components, such as ion concentrations, into the RNA model offers a clear pathway to address this in future work (Yao et al., 2023). Another limitation of our framework is that it does not incorporate gene flow. A theoretical study by Nosil and Flaxman (2010) showed that although divergence under uniform selection can proceed despite low levels of gene flow, higher rates of gene flow impede divergence, severely constraining speciation under uniform selective regimes. Thus, divergent selection may represent the predominant driver of speciation in the presence of ongoing gene flow.

Previously, Kalirad et al. (2024) found that under uniform selection, smaller populations show faster accumulation of RI due to having lower mutational robustness compared to larger populations. Our results, however, show that as population size increases, populations evolving under divergent selection accumulate more RI compared to uniform selection. Since drift becomes weaker with increasing population size, this result indicates that under divergent selection, RI is driven by efficient selection of divergent alleles towards different environmental optima.

Overall, our findings demonstrate that divergent selection is a more potent driver of postzygotic RI than uniform selection, provided the environmental distance is sufficiently pronounced. While our framework uses discrete intervals for environmental distance, natural habitats are inherently multidimensional, with continuously varying axes such as temperature and humidity. How varying multiple environmental components shape accumulation of incompatibilities in natural populations will be a critical avenue for future empirical research to address.

## Acknowledgements

R.B.R.A. and S.H. acknowledge the use of the Sabine Cluster and the advanced support from the Research Computing Data Core at the University of Houston to carry out the research presented here. R.B.R.A. and C.L.B. thank the U.S. National Science Foundation for support (DEB-2014566 to R.B.R.A.; DEB-2014943 to C.L.B.).

## References

1. Ancel, L. W., & Fontana, W. (2000). Plasticity, evolvability, and modularity in RNA. Journal of Experimental Zoology, 288(3), 242–283. 10.1002/1097-010x(20001015)288:3<242::aid-jez5>3.0.co;2-o

2. Anderson, C. J. R., & Harmon, L. (2014). Ecological and mutation-order speciation in digital organisms. The American Naturalist, 183(2), 257–268. 10.1086/674359

3. Anderson, J. B., Funt, J., Thompson, D. A., Prabhu, S., Socha, A., Sirjusingh, C., Dettman, J. R., Parreiras, L., Guttman, D. S., Regev, A., & Kohn, L. M. (2010). Determinants of divergent adaptation and Dobzhansky-Muller interaction in experimental yeast populations. Current Biology, 20(15), 1383–1388. 10.1016/j.cub.2010.06.022

4. Anderson, S. A. S., & Weir, J. T. (2022). The role of divergent ecological adaptation during allopatric speciation in vertebrates. Science, 378(6625), 1214–1218. 10.1126/science.abo7719

5. Bendixsen, D. P., Gilchrist, C., Haberkorn, C., Persson, K., Geijer, C., Warringer, J., & Stelkens, R. (2025). Reproductive isolation due to divergent ecological selection is accompanied by vast genomic instability in experimentally evolved yeast populations. Molecular Ecology, 34(22). 10.1111/mec.70110

6. Bolnick, D. I., & Near, T. J. (2005). Tempo of hybrid inviability in centrarchid fishes (Teleostei: Centrarchidae). Evolution, 59(8), 1754–1767. 10.1111/j.0014-3820.2005.tb01824.x

7. Chevin, L.-M., Decorzent, G., & Lenormand, T. (2014). Niche dimensionality and the genetics of ecological speciation: Genetics of multifarious speciation. Evolution, 68(5), 1244–1256. 10.1111/evo.12346

8. Costanzo, M., VanderSluis, B., Koch, E. N., Baryshnikova, A., Pons, C., Tan, G., Wang, W., Usaj, M., Hanchard, J., Lee, S. D., Pelechano, V., Styles, E. B., Billmann, M., van Leeuwen, J., van Dyk, N., Lin, Z.-Y., Kuzmin, E., Nelson, J., Piotrowski, J. S., … Boone, C. (2016). A global genetic interaction network maps a wiring diagram of cellular function. Science, 353(6306). 10.1126/science.aaf1420

9. Coughlan, J. M., & Matute, D. R. (2020). The importance of intrinsic postzygotic barriers throughout the speciation process. Philosophical Transactions of the Royal Society B: Biological Sciences, 375(1806), 20190533. 10.1098/rstb.2019.0533

10. Coyne, J. A., & Orr, H. A. (1989). Patterns of speciation in Drosophila. Evolution, 43(2), 362–381. 10.1111/j.1558-5646.1989.tb04233.x

11. Coyne, J. A., & Orr, H. A. (2004). Speciation. Oxford University Press.

12. Dettman, J. R., Anderson, J. B., & Kohn, L. M. (2008). Divergent adaptation promotes reproductive isolation among experimental populations of the filamentous fungus *Neurospora*. BMC Evolutionary Biology, 8(1), 35. 10.1186/1471-2148-8-35

13. Dettman, J. R., Sirjusingh, C., Kohn, L. M., & Anderson, J. B. (2007). Incipient speciation by divergent adaptation and antagonistic epistasis in yeast. Nature, 447(7144), 585–588. 10.1038/nature05856

14. Dobzhansky, T. (1937). Genetics and the origin of species. Columbia Univ. Press.

15. Draghi, J. A., Parsons, T. L., & Plotkin, J. B. (2011). Epistasis increases the rate of conditionally neutral substitution in an adapting population. Genetics, 187(4), 1139–1152. 10.1534/genetics.110.125997

16. Draghi, J. A., Parsons, T. L., Wagner, G. P., & Plotkin, J. B. (2010). Mutational robustness can facilitate adaptation. Nature, 463(7279), 353–355. 10.1038/nature08694

17. Edmands, S. (2002). Does parental divergence predict reproductive compatibility? Trends in Ecology & Evolution, 17(11), 520–527. 10.1016/s0169-5347(02)02585-5

18. Fisher, R. A. (1930). The genetical theory of natural selection. Oxford University Press.

19. Fox, J., & Weisberg, S. (2019). An R companion to applied regression (Third). Sage. https://socialsciences.mcmaster.ca/jfox/Books/Companion/

20. Frayer, M. E., Robles, N. V., Rodríguez-Barrera, M. J., Coughlan, J. M., & Schumer, M. (2025). The molecular evolutionary basis of species formation revisited. Trends in Genetics, 41(12), 1068–1095. 10.1016/j.tig.2025.07.003

21. Funk, D. J., Nosil, P., & Etges, W. J. (2006). Ecological divergence exhibits consistently positive associations with reproductive isolation across disparate taxa. Proceedings of the National Academy of Sciences, 103(9), 3209–3213. 10.1073/pnas.0508653103

22. Giraud, T., & Gourbière, S. (2012). The tempo and modes of evolution of reproductive isolation in fungi. Heredity, 109(4), 204–214. 10.1038/hdy.2012.30

23. Jarrett, B. J. M., Downing, P. A., & Svensson, E. I. (2025). Meta-analysis reveals that phenotypic plasticity and divergent selection promote reproductive isolation during incipient speciation. Nature Ecology & Evolution, 9(5), 833–844. 10.1038/s41559-025-02687-7

24. Jewell, C., Papineau, A. D., Freyre, R., & Moyle, L. C. (2012). Patterns of reproductive isolation in *Nolana* (Chilean bellflower). Evolution, 66(8), 2628–2636. 10.1111/j.1558-5646.2012.01607.x

25. Jost, L. (2008). *G*_ST_ and its relatives do not measure differentiation. Molecular Ecology, 17(18), 4015–4026. 10.1111/j.1365-294x.2008.03887.x

26. Kalirad, A., & Azevedo, R. B. R. (2017). Spiraling complexity: A test of the snowball effect in a computational model of RNA folding. Genetics, 206(1), 377–388. 10.1534/genetics.116.196030

27. Kalirad, A., Burch, C. L., & Azevedo, R. B. R. (2024). Genetic drift promotes and recombination hinders speciation on holey fitness landscapes (L. Wahl, Ed.). PLOS Genetics, 20(1), e1011126. 10.1371/journal.pgen.1011126

28. Kvitek, D. J., & Sherlock, G. (2011). Reciprocal sign epistasis between frequently experimentally evolved adaptive mutations causes a rugged fitness landscape (J. Zhang, Ed.). PLoS Genetics, 7(4), e1002056. 10.1371/journal.pgen.1002056

29. Larcombe, M. J., Holland, B., Steane, D. A., Jones, R. C., Nicolle, D., Vaillancourt, R. E., & Potts, B. M. (2015). Patterns of reproductive isolation in *Eucalyptus*—a phylogenetic perspective. Molecular Biology and Evolution, 32(7), 1833–1846. 10.1093/molbev/msv063

30. Lenth, R. V., & Piaskowski, J. (2026). Emmeans: Estimated marginal means, aka least-squares means [R package version 2.0.3]. https://CRAN.R-project.org/package=emmeans

31. Lijtmaer, D. A., Mahler, B., & Tubaro, P. L. (2003). Hybridization and postzygotic isolation patterns in pigeons and doves. Evolution, 57(6), 1411–1418. 10.1111/j.0014-3820.2003.tb00348.x

32. Liti, G., Barton, D. B. H., & Louis, E. J. (2006). Sequence diversity, reproductive isolation and species concepts in *Saccharomyces*. Genetics, 174(2), 839–850. 10.1534/genetics.106.062166

33. Lorenz, R., Bernhart, S. H., Höner zu Siederdissen, C., Tafer, H., Flamm, C., Stadler, P. F., & Hofacker, I. L. (2011). ViennaRNA package 2.0. Algorithms for Molecular Biology, 6(1). 10.1186/1748-7188-6-26

34. Moyle, L. C., Olson, M. S., & Tiffin, P. (2004). Patterns of reproductive isolation in three angiosperm genera. Evolution, 58(6), 1195–1208. 10.1111/j.0014-3820.2004.tb01700.x

35. Muller, H. (1942). Isolating mechanisms, evolution, and temperature. Biology Symposium, 6, 71–125.

36. Nosil, P. (2013). Reproductive isolation. In Brenner’s encyclopedia of genetics (pp. 173–176). Elsevier. 10.1016/b978-0-12-374984-0.01307-3

37. Nosil, P. (2012, March). Ecological speciation. Oxford University Press. 10.1093/acprof:osobl/9780199587100.001.0001

38. Nosil, P., & Flaxman, S. M. (2010). Conditions for mutation-order speciation. Proceedings of the Royal Society B: Biological Sciences, 278(1704), 399–407. 10.1098/rspb.2010.1215

39. Ono, J., Gerstein, A. C., & Otto, S. P. (2017). Widespread genetic incompatibilities between first-step mutations during parallel adaptation of *Saccharomyces cerevisiae* to a common environment (L. D. Hurst, Ed.). PLOS Biology, 15(1), e1002591. 10.1371/journal.pbio.1002591

40. Presgraves, D. C. (2002). Patterns of postzygotic isolation in *Lepidoptera*. Evolution, 56(6), 1168–1183. 10.1111/j.0014-3820.2002.tb01430.x

41. Rabosky, D. L., & Matute, D. R. (2013). Macroevolutionary speciation rates are decoupled from the evolution of intrinsic reproductive isolation in *Drosophila* and birds. Proceedings of the National Academy of Sciences, 110(38), 15354– 15359. 10.1073/pnas.1305529110

42. Sasa, M. M., Chippindale, P. T., & Johnson, N. A. (1998). Patterns of postzygotic isolation in frogs. Evolution, 52(6), 1811–1820. 10.1111/j.15585646.1998.tb02258.x

43. Schluter, D. (2009). Evidence for ecological speciation and its alternative. Science, 323(5915), 737–741. 10.1126/science.1160006

44. Scopece, G., Musacchio, A., Widmer, A., & Cozzolino, S. (2007). Patterns of reproductive isolation in mediterranean deceptive orchids. Evolution, 61(11), 2623– 2642. 10.1111/j.1558-5646.2007.00231.x

45. Stelkens, R. B., Young, K. A., & Seehausen, O. (2010). The accumulation of reproductive incompatibilities in African cichlid fish. Evolution, 64(3), 617–633. 10.1111/j.1558-5646.2009.00849.x

46. Van Nimwegen, E., Crutchfield, J. P., & Huynen, M. (1999). Neutral evolution of mutational robustness. Proceedings of the National Academy of Sciences, 96(17), 9716–9720. 10.1073/pnas.96.17.9716

47. Wagner, A. (2007). Robustness and evolvability: A paradox resolved. Proceedings of the Royal Society B: Biological Sciences, 275(1630), 91–100. 10.1098/rspb.2007.1137

48. Yao, H.-T., Lorenz, R., Hofacker, I. L., & Stadler, P. F. (2023). Mono-valent salt corrections for RNA secondary structures in the ViennaRNA package. Algorithms for Molecular Biology, 18(1). 10.1186/s13015-023-00236-0

