## Supplemental Data 1 for "Divergent selection causes genetic incompatibilities to accumulate faster than uniform selection"

### Supplementary information

#### Supplementary figures

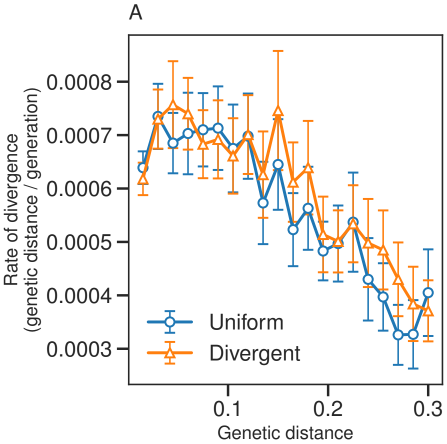



Figure S1: **Rate of divergence as a function of genetic distance across selection regimes.** Mean rates of divergence are shown for the uniform (blue circles) and divergent (orange triangles) treatments. While both treatments showed declining rates of divergence, the uniform selection treatment showed a lower overall rate. Simulations were conducted with an environmental displacement of $d = 2$ from the parental optimum, corresponding to an inter-lineage distance of $2d = 4$. Error bars represent 95% confidence intervals.

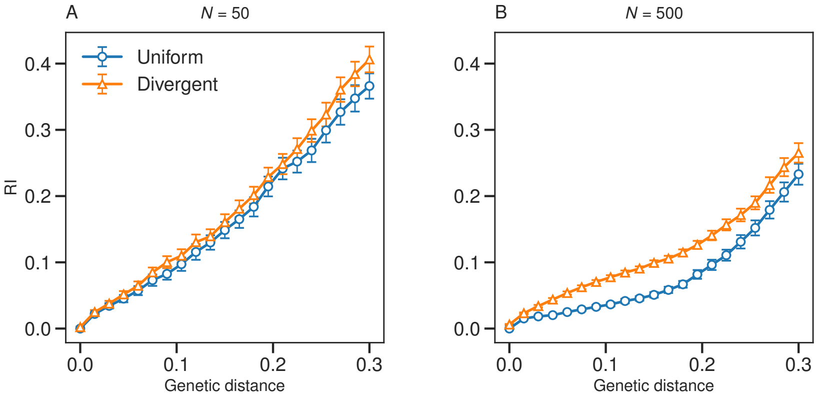


Figure S2: **Accumulation of RI for different population sizes.** For both $N = 50$ and $N = 500$, divergent selection exhibits overall higher RI accumulation than uniform selection. However, the difference in RI between the treatments is higher for $N = 500$. Simulations were conducted with an environmental displacement of $d = 2$ from the parental optimum, corresponding to an inter-lineage distance of $2d = 4$. Error bars represent 95% confidence intervals.

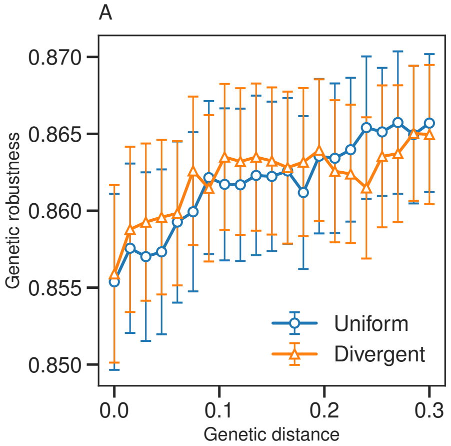


Figure S3: **Change in genetic robustness with genetic divergence.** Genetic robustness increases for both treatments as divergence proceeds, but does not differ significantly between treatments. Simulations were conducted with an environmental displacement of $d = 2$ from the parental optimum, corresponding to an inter-lineage distance of $2d = 4$. Error bars represent 95% confidence intervals.

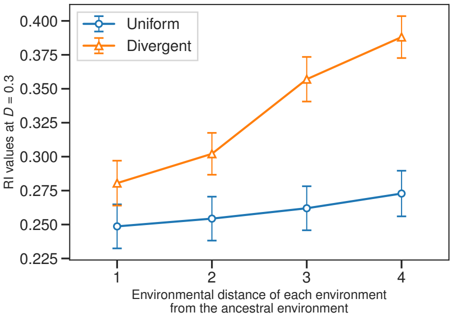


Figure S4: **RI as a function of environmental distance at $D = 0.3$.** Mean RI values are plotted for uniform (blue circles) and divergent (orange triangles) selection regimes across environmental distances ($d = 1, 2, 3, 4$) from the ancestral state. RI values differ significantly between selection treatments across all distance levels ($d = 1$: $P = 0.007$; $d = 2$, $d = 3$ and $d = 4$: $P < 0.0001$; based on 10,000 bootstrap replicates). Error bars represent 95% confidence intervals.

### Supplementary tables

Table S1: ANOVA table for multiple regression of divergence rate.

| **Predictor** | **Sum of Squares** | **Df** | $F$ | $P$ |
|---|---|---|---|---|
| Genetic distance | 0.00012255 | 19 | 23.6228 | $< 0.0001$ |
| Treatment | 0.00000215 | 1 | 7.8756 | 0.005 |
| Residuals | 0.00217863 | 7979 | | |

Genetic distance and treatment were analyzed as fixed effects. The full model interaction (Genetic distance $\times$ Treatment) was non-significant ($P = 0.699$) and accounted for negligible variance ($\eta^2 = \text{SS}_{\text{interaction}}/\text{SS}_{\text{total}} = 0.001$), so we omitted the interaction term and used a model without interaction instead. EMM ratio (Divergent / Uniform) = 1.06 (95% CI: 1.02–1.10, $P = 0.005$ against $H_0 : \text{ratio} = 1$).

Table S2: ANOVA table for ANCOVA model of multiple regression of RI.

| **Predictor** | **Sum of Squares** | **Df** | $F$ | $P$ |
|---|---|---|---|---|
| Number of generations | 45.317 | 1 | 9013.13 | $< 0.0001$ |
| Treatment | 2.605 | 1 | 518.05 | $< 0.0001$ |
| Residuals | 42.220 | 8397 | | |

Number of generations was analyzed as a continuous predictor and treatment as a fixed effect. Although the full model interaction (Number of generations $\times$ Treatment) was statistically significant ($P < 0.0001$), its effect size was small ($\eta^2 = \text{SS}_{\text{interaction}}/\text{SS}_{\text{total}} = 0.02$), so we omitted the interaction term and used a model without interaction instead. EMM ratio (Divergent / Uniform) = 1.34 (95% CI: 1.31–1.38, $P < 0.0001$ against $H_0 : \text{ratio} = 1$).

Table S3: ANOVA table for multiple regression of RI.

| **Predictor** | **Sum of Squares** | **Df** | $F$ | $P$ |
|---|---|---|---|---|
| Genetic distance | 53.364 | 20 | 654.15 | $< 0.0001$ |
| Treatment | 1.524 | 1 | 373.64 | $< 0.0001$ |
| Residuals | 34.173 | 8378 | | |

Genetic distance and treatment were analyzed as fixed effects. Although the full model interaction (Genetic distance $\times$ Treatment) was statistically significant ($P < 0.0001$), its effect size was small ($\eta^2 = \text{SS}_{\text{interaction}}/\text{SS}_{\text{total}} = 0.005$), so we omitted the interaction term and used a model without interaction instead. EMM ratio (Divergent / Uniform) = 1.25 (95% CI: 1.22–1.28, $P < 0.0001$ against $H_0 : \text{ratio} = 1$).

Table S4: ANOVA table for multiple regression of RI when $N = 50$.

| **Predictor** | **Sum of Squares** | **Df** | $F$ | $P$ |
|---|---|---|---|---|
| Genetic distance | 112.972 | 20 | 637.64 | $< 0.0001$ |
| Treatment | 0.546 | 1 | 61.61 | $< 0.0001$ |
| Residuals | 74.217 | 8378 | | |

Genetic distance and treatment were analyzed as fixed effects. The full model interaction (Genetic distance $\times$ Treatment) was non-significant ($P = 0.11$) and accounted for negligible variance ($\eta^2 = \text{SS}_{\text{interaction}}/\text{SS}_{\text{total}} = 0.001$), so we omitted the interaction term and used a model without interaction instead. EMM ratio (Divergent / Uniform) = 1.1 (95% CI: 1.07–1.12, $P = 0.005$ against $H_0 : \text{ratio} = 1$).

Table S5: ANOVA table for multiple regression of RI when $N = 500$.

| **Predictor** | **Sum of Squares** | **Df** | $F$ | $P$ |
|---|---|---|---|---|
| Genetic distance | 38.550 | 20 | 703.74 | $< 0.0001$ |
| Treatment | 2.648 | 1 | 966.79 | $< 0.0001$ |
| Residuals | 22.947 | 8378 | | |

Genetic distance and treatment were analyzed as fixed effects. Although the full model interaction (Genetic distance $\times$ Treatment) was statistically significant ($P < 0.0001$), its effect size was small ($\eta^2 = \text{SS}_{\text{interaction}}/\text{SS}_{\text{total}} = 0.005$), so we omitted the interaction term and used a model without interaction instead. EMM ratio (Divergent / Uniform) = 1.46 (95% CI: 1.42–1.49, $P < 0.0001$ against $H_0: \text{ratio} = 1$).

Table S6: ANOVA table for multiple regression of strong incompatibility count.

| **Predictor** | **Sum of Squares** | **Df** | $F$ | $P$ |
|---|---|---|---|---|
| Genetic distance | 479.04 | 20 | 406.75 | $< 0.0001$ |
| Treatment | 0.52 | 1 | 8.91 | 0.003 |
| Residuals | 493.35 | 8378 | | |

Genetic distance and treatment were analyzed as fixed effects. The full model interaction (Genetic distance $\times$ Treatment) was non-significant ($P = 0.89$) and accounted for negligible variance ($\eta^2 = \text{SS}_{\text{interaction}}/\text{SS}_{\text{total}} = 0.0008$), so we omitted the interaction term and used a model without interaction instead. EMM ratio (Divergent / Uniform) = 1.04 (95% CI: 1.01–1.07, $P = 0.003$ against $H_0: \text{ratio} = 1$).

Table S7: ANOVA table for multiple regression of weak incompatibility count.

| **Predictor** | **Sum of Squares** | **Df** | $F$ | $P$ |
|---|---|---|---|---|
| Genetic distance | 22158.4 | 20 | 807.02 | $< 0.0001$ |
| Treatment | 1048.4 | 1 | 763.65 | $< 0.0001$ |
| Residuals | 11501.8 | 8378 | | |

Genetic distance and treatment were analyzed as fixed effects. Although the full model interaction (Genetic distance $\times$ Treatment) was statistically significant ($P < 0.0001$), its effect size was small ($\eta^2 = \text{SS}_{\text{interaction}}/\text{SS}_{\text{total}} = 0.007$), so we omitted the interaction term and used a model without interaction instead. EMM ratio (Divergent / Uniform) = 1.25 (95% CI: 1.23–1.27, $P < 0.0001$ against $H_0: \text{ratio} = 1$).

Table S8: ANOVA table for multiple regression of genetic robustness.

| **Predictor** | **Sum of Squares** | **Df** | $F$ | $P$ |
|---|---|---|---|---|
| Genetic distance | 0.0528 | 20 | 2.12 | 0.003 |
| Treatment | 0.0002 | 1 | 0.15 | 0.7 |
| Residuals | 10.4284 | 8378 | | |

Genetic distance and treatment were analyzed as fixed effects. The full model interaction (Genetic distance $\times$ Treatment) was non-significant ($P = 1.000$) and accounted for negligible variance ($\eta^2 = \text{SS}_{\text{interaction}}/\text{SS}_{\text{total}} = 0.0005$), so we omitted the interaction term and used a model without interaction instead. EMM ratio (Divergent / Uniform) = 1.00 (95% CI: 0.999–1.002, $P = 0.7$ against $H_0 : \text{ratio} = 1$).

Table S9: ANOVA table for multiple regression of RI in the low mutation supply regime.

| **Predictor** | **Sum of Squares** | **Df** | $F$ | $P$ |
|---|---|---|---|---|
| Genetic distance | 256.105 | 20 | 642.151 | $< 0.0001$ |
| Treatment | 0.509 | 1 | 25.513 | $< 0.0001$ |
| Residuals | 167.067 | 8378 | | |

Genetic distance and treatment were analyzed as fixed effects. The interaction term (Expected $D \times$ Treatment) was not significant ($P = 0.98$) and accounted for negligible variance ($\eta^2 = 0.0004$), so we omitted the interaction term and used a model without interaction instead. EMM ratio (Divergent / Uniform) = 1.06 (95% CI: 1.03–1.08, $P < 0.0001$ against $H_0 : \text{ratio} = 1$).
